# Bacterial infection-associated inflammatory stress induces cellular senescence and skeletal muscle pathology in aged mice

**DOI:** 10.64898/2026.12.09.772609

**Authors:** Konstantinos Papanikolaou, Pieter J. Koopmans, Angad Yadav, Taylor J. Lundgren, Robert P. Richter, Jillian R. Richter, Cory M. Dungan, Benjamin F. Miller, Anna E. Thalacker-Mercer, Robert T. Mankowski, Matthew J. Yousefzadeh, Davis A. Englund

## Abstract

Severe bacterial infection disproportionately drives prolonged skeletal muscle dysfunction in older compared with younger adults, contributing to persistent functional decline and physical disability. The mechanisms underlying age-related impairments in muscle recovery following infection are not fully understood. We hypothesized that the acute stress response triggered by infection engages cellular senescence pathways, locking cells into a persistent maladaptive state that impedes long-term muscle recovery with aging. To test this concept, we used lipopolysaccharide (LPS)-induced endotoxemia to model infection-associated inflammatory stress and examine whether it induces cellular senescence and skeletal muscle pathology in young and aged mice. During the early response to LPS, transcriptomic and proteomic analyses revealed broad molecular changes consistent with cellular senescence in skeletal muscle from aged mice compared with that from young mice. A proteomic signature consistent with cellular senescence remained evident seven days after LPS administration in skeletal muscle from aged mice compared with that from young mice, along with enrichment of muscle stress and repair pathways. Targeted analyses at seven days also demonstrated core features of cellular senescence in skeletal muscle from aged mice treated with LPS. Consistent with a senescent phenotype, skeletal muscle from aged LPS-treated mice exhibited features of mitochondrial damage, atrophy, and fibrosis. These findings suggest that cellular senescence may represent a tractable mechanism contributing to failed muscle recovery following bacterial infection-associated inflammatory stress during aging.

## 1. Introduction

Severe bacterial infection can impair skeletal muscle function in both younger and older adults, but older adults generally experience slower recovery and a greater risk of persistent functional decline ^1, 2^. Even after the infection is resolved, many older adults experience sustained muscle dysfunction that increases vulnerability to frailty, disability, loss of independence, and rehospitalization ^3, 4^. The initial innate immune response to bacterial infections triggers a robust inflammatory response that may contribute to these lasting effects on muscle health. However, the biological mechanisms linking an acute inflammatory insult to prolonged skeletal muscle pathology remain poorly understood. Understanding these processes could reveal druggable targets to limit the lasting consequences of infection-associated inflammatory stress in older adults.

Cellular senescence provides a potential explanation for how an acute insult produces lasting changes in tissue health. In response to cellular stress and/or damage, cells can engage a senescence program accompanied by profound changes in metabolism, inflammatory signaling, and secretory activity ^5–8^. Senescent cells disrupt the function of neighboring and distal cells, ultimately compromising tissue homeostasis and repair capacity ^9–12^. In skeletal muscle, senescence develops with aging and in response to pathological stress, and interventions targeting senescent cells can improve muscle structure, function, and regeneration ^13–16^. Senescence therefore represents a plausible and tractable mechanism through which an acute stressor may lock cells into a persistent maladaptive state, contributing to prolonged skeletal muscle pathology.

To test the hypothesis that acute infection-associated inflammatory stress induces cellular senescence and skeletal muscle pathology with aging, we used endotoxemia induced by lipopolysaccharide (LPS) as a model of systemic inflammatory stress in young and old mice ^17^. During the early response to LPS, transcriptomic and proteomic analyses revealed a senescent phenotype in skeletal muscle from aged mice compared with that from young mice. Proteomic and targeted analyses demonstrated that this phenotype remained evident seven days after LPS administration. In skeletal muscle from aged mice, the senescent phenotype was accompanied by mitochondrial damage, myofiber atrophy, and fibrosis. These findings suggest cellular senescence may represent a tractable mechanism contributing to persistent skeletal muscle pathology following inflammatory stress with aging.

## 2. Methods

### 2.1 Experimental model

Male C57BL/6N mice aged 4 months and 24 months were obtained from the Aging Rodent Colony at the National Institute of Aging. Animals were housed in groups within ventilated cages under controlled environmental conditions (25 °C, 30–70% relative humidity, and a 12-h light/dark cycle) and provided unrestricted access to standard chow and water ad libitum. Experimental procedures involving laboratory mice were reviewed and approved by the Institutional Animal Care and Use Committee of Columbia University (Protocol AC-AABV1653). Mice were challenged with an intraperitoneal injection of LPS (4mg/kg) from *Escherichia coli* O55:B5 (Sigma-Aldrich, Cat# L6529) dissolved in sterile PBS or an equivalent volume of pathogen-free PBS for control. 6 hours, 24 hours and 7 days following injections, mice were euthanized for tissue collection. Survival rates were 100% and 40% in young and old mice, respectively, following the LPS challenge.

### 2.2 Tissue processing

Immediately following euthanasia, skeletal muscles were excised and flash-frozen in liquid nitrogen and stored at −80 °C for RNA, DNA and protein extraction. For histochemical analyses, additional skeletal muscles were collected and incubated in fixative solution containing 1:20 w/v of 9% glyoxal and 8% acetic acid (pH 4.5) for 48 hours on an orbital shaker at 4 °C. Fresh fixative solution was added at 24 hours. Next, samples were washed with 0.1 M PBS (pH 7.4) and cryoprotected at 4 °C by sequential incubation in graded sucrose solutions (w/v): 10% and 30% for 4 hours each, followed by 45% overnight. Lastly, skeletal muscle samples were covered with Tissue Tek Optimal Cutting Temperature (OCT) compound (Sakura Finetek, Torrance, CA, USA), and quickly frozen in liquid nitrogen-cooled isopentane and stored at −80 °C for future analysis.

### 2.3 RNA isolation and RT qPCR

Total RNA was extracted from approximately 25-30 mg of whole-tissue quadriceps homogenates obtained from young and old male mice using TRIzol Reagent (Invitrogen, Austin, TX, USA) according to the manufacturer’s instructions. RNA concentration and purity were assessed using a NanoDrop One microvolume spectrophotometer (Thermo Fisher Scientific, Waltham, MA, USA). Complementary DNA (cDNA) was synthesized from 1,000 ng of total RNA using M-MLV reverse transcriptase (Invitrogen). Quantitative real-time PCR was subsequently performed using the PerfeCTa FastMix II Low ROX (QuantaBio) on a QuantStudio 5 Real-Time PCR System (Thermo Fisher Scientific). Relative gene expression was calculated using the ΔΔCt method and normalized to the housekeeping gene *Tbp*. RT qPCR assays were purchased from Integrated DNA Technologies (IDT, Coralville, IA, USA). Assay IDs are provided in Supplemental Table 1.

### 2.4 RNA-sequencing

Library preparation was performed by Azenta Life Sciences (Azenta Corp. Inc., South Plainfield, NJ, USA). Total RNA concentration and quality were determined using a Qubit fluorometer (Invitrogen). cDNA libraries were prepared using the NEBNext Ultra II RNA Library Prep Kit (Illumina, San Diego, CA, USA, Cat# 20020595) according to the manufacturer’s instructions. The concentration and size distribution of the completed libraries were determined using an Agilent TapeStation 4200 (Agilent Technologies, Palo Alto, CA, USA) and Qubit fluorometry (Life Technologies, Carlsbad, CA, USA). The sequencing libraries were multiplexed and clustered onto a flowcell on the Illumina NovaSeq instrument according to the manufacturer’s instructions. The samples were sequenced using a 2x150 bp paired-end (PE) configuration. Image analysis and base calling were conducted by the NovaSeq Control Software (NCS). Raw sequence data generated from Illumina NovaSeq was converted into FASTQ files and de-multiplexed using Illumina bcl2fastq 2.20 software. Raw FASTQ files were initially uploaded to and processed in Partek Flow. Alignment was performed using STAR 2.7.8a and quantified to annotation model mm39. Features with a maximum count < 10 across 50% of samples were removed prior to downstream analysis for noise reduction. Normalization and differential expression analysis were performed using DESeq2, with sequencing batch used as a covariate. Differentially expressed genes (DEGs) were identified at a Benjamini-Hochberg false discovery rate (FDR) adjusted p-value < 0.05 and a Log2 fold-change cutoff of 0.5. Gene set enrichment analysis (GSEA) was performed in RStudio using the entire ranked gene list in the clusterProfiler package ^18^ against the Kyoto Encyclopedia of Genes and Genomes Project database (KEGG). Gene sets with a Benjamini-Hochberg adjusted p-value of < 0.05 are reported. Visualization and pathway analyses were performed in R (v4.6).

### 2.5 DNA isolation and PCR

Total DNA was extracted from approximately 10 mg of quadriceps muscle from young and old male mice using the QIAmp DNA Micro Kit (Qiagen, Hilden, Germany, Cat# 56304) according to the manufacturer’s instructions. DNA concentration and purity were determined using a NanoDrop One microvolume spectrophotometer (Thermo Fisher Scientific, Waltham, MA, USA). Mitochondrial DNA (mtDNA) damage was assessed using a qPCR-based long amplicon assay for determination of a short (∼200 bp) mtDNA part and long-range PCR for determination of a long (10 kb) mtDNA fragment. Long-range PCR was performed using the Takara LA Taq DNA Polymerase Kit (Takara Bio, Kusatsu, Japan) to amplify a 10-kb mtDNA fragment spanning the ND5 to ND1 genes and encompassing more than two-thirds of the mitochondrial genome. Amplification was carried out on a MiniAmp Plus Thermal Cycler (Invitrogen, USA) using the following cycling conditions: initial denaturation at 94°C for 1 min followed by 18 cycles of 94°C for 15 s and 64°C for 12 min, followed by a final extension at 72°C for 10 min. A 200-bp short mtDNA fragment was amplified by qPCR as a reference target. Amplification was performed using the following thermal profile: 95°C for 2 min, followed by 40 cycles of 95°C for 15 s and 60°C for 30 s. The short fragment served as an amplification control, whereas the long fragment was used to evaluate mtDNA integrity. PCR products from both the long and short mtDNA fragments were separated on 1% agarose gels and electrophoresed for 45 min at 100 V. Gels were imaged, and band intensities were quantified using the Image Lab software (Bio-Rad, Hercules, CA, USA). mtDNA damage was estimated by calculating the ratio of the short fragment signal to the long fragment signal, with a higher ratio indicating reduced amplification of the long fragment and, thus, greater mtDNA damage. Primer sequences for the amplification of long and short mtDNA fragments by PCR and qPCR are provided in Supplemental Table 2.

### 2.6 Protein isolation and western blot

Total protein lysates were prepared from flash-frozen quadriceps muscle tissue collected from young and old male mice using cell lysis buffer (Cell Signaling Technology, Danvers, MA, USA, Cat# 9803) supplemented with a protease inhibitor cocktail (Thermo Fisher Scientific, Cat# 87786) and phenylmethylsulfonyl fluoride (PMSF) (Cell Signaling Technology, Cat# 8553). Protein concentration was quantified using the DC Protein Assay Kit II (Bio-Rad, Cat# 5000112). For western blot, samples were mixed with Laemmli sample buffer and heated at 95 °C for 5 min or at 37 °C for 30 min. Equal amounts of protein (30 μg) were separated by SDS–PAGE using Bio-Rad Stain-Free TGX gels and transferred to polyvinylidene fluoride (PVDF) membranes (Bio-Rad Cat# 1704157). Membranes were blocked in 5% non-fat dry milk prepared in TBST for 1 hour at room temperature and incubated overnight at 4 °C with anti-γH2AX (rabbit IgG, Cell Signaling Technology, Cat 9718; 1:1,000 dilution), anti-p21 (rabbit IgG, Abcam, Cambridgeshire, UK, Cat# ab188224; 1:1,000 dilution), anti-Lamin B1 (rabbit IgG, Cell Signaling Technology, Cat# 12586; 1:1,000 dilution) or Total OXPHOS Rodent Antibody Cocktail (mouse IgG, Abcam, Cat# ab110413; 1:1,000 dilution). Following primary antibody incubation, membranes were washed in Tris-buffered saline containing 0.1% Tween-20 (TBST) and incubated for 1 h at room temperature with HRP-conjugated anti-rabbit or anti-mouse IgG secondary antibody (Cell Signaling Technology, Cat# 7074; 1:10,000 dilution). Following TBST washes, protein bands were detected using enhanced chemiluminescence and imaged on a ChemiDoc Imaging System (Bio-Rad). Total protein stain served as the loading control for normalization. Densitometric analysis was performed using the Image Lab software (Bio-Rad).

### 2.7 Proteomics

Proteomics sample preparation and liquid chromatography mass-spectrometry analysis (LC-MS) were performed by the Oklahoma Medical Research Foundation Nathan Shock Center Multiplexing Protein Analysis Core. A 100 µg aliquot of protein from quadriceps muscle was reduced, alkylated using iodoacetamide, and digested with trypsin as previously described ^19^. Peptides were further desalted using HLB cartridges per the manufacturer’s protocol. Desalted peptides were dried completely using a SpeedVac (Thermo Fisher Scientific), then suspended in 100 µL of 0.1% formic acid in water for analysis by liquid chromatography mass-spectrometry.

For discovery proteomics (DIA), liquid chromatography separation was performed using a 75µM x 15cm PepMap Neo column (ThermoFisher Scientific, Waltham, MA, USA) and a segmented linear gradient (0-30% B from 0-54 minutes, 30-50% B from 54-59 minutes) using 0.1% formic acid in water as solvent A, and 0.1% formic acid in 80/20 acetonitrile/water as solvent B. Mass spectra were acquired on an Orbitrap Exploris 480. Precursor scans were collected from 300-1100 m/z at a resolution of 15,000, and fragment scans were collected by data-independent acquisition windows of 20 m/z from 350-950 m/z with no overlap at a resolution of 30,000. For protein identification and quantification, data were analyzed using DIANN (v2.6.1 Academia) library-free search with default settings. Differential abundance analyses were performed using a LIMMA-based linear modeling with Log2 normalization and Benjamini-Hochberg false discovery rate (FDR) correction. Proteins with an FDR < 0.05 were considered significantly differentially abundant, without a fold-change cutoff. Pathway overrepresentation analyses were performed in STRING and visualization of enriched hallmark gene sets was performed in R (v4.6) ^20^.

For targeted proteomics, liquid chromatography separation was performed using a 15 cm x 75 µm PicoFrit column (New Objective) packed with Aeris 3.6 µm C18 beads (Phenomenex, Torrance, CA, USA) and a 60-minute linear gradient from 2% to 60% B, using 0.1% formic acid in water as solvent A and 0.1% formic acid in 80/20 acetonitrile/water as solvent B. Mass spectra were acquired on a Stellar mass spectrometer (Thermo Fisher Scientific), operating in the PRM mode. MS1 full scans from 350-1250 m/z were collected at a scan rate of 67 kDa/s, and product ions were isolated with a Q1 resolution of 1.2 and scanned at a rate of 67 kDa/s. Peptides and proteins were quantified using Skyline (v.26.1). Heatmaps were generated using z-score normalized values of curated pathway/protein lists.

### 2.8 Histochemistry

Frozen quadriceps muscles embedded in OCT compound from young and old male mice were sectioned at a thickness of 7 μm using a Leica CM3050 S cryostat (Leica Biosystems, Deer Park, IL, USA) maintained at −23°C. Sections were air-dried at room temperature for 1 h and stored at −20°C until analysis. For assessment of total fiber number, cross-sectional area (CSA), and myonuclear content, muscle cross-sections were incubated with an anti-dystrophin antibody (rabbit IgG, Abcam, Cat# ab15277,1:100 dilution) for 90 minutes at room temperature. Following PBS washes, sections were incubated for 90 minutes with Alexa Fluor 647 goat anti-rabbit IgG (Invitrogen, 1:200 dilution). Sections were mounted using SlowFade Gold Antifade mounting medium with DAPI (Invitrogen) for nuclear staining and coverslipping. To quantify fibrosis, quadriceps cross-sections were stained with Picrosirius Red (PSR; Abcam, Cat# ab150681) according to the manufacturer’s instructions.

### 2.9 Microscopy and image quantification

Whole-muscle cross-section images were captured with a Nikon ECLIPSE Ti2 microscope (Nikon, Melville, NY, USA) at 20× magnification and tiled using the NIS-Elements software. Fiber number, cross-sectional area, and myonuclear content were quantified on whole muscle cross sections with the MuscleJ2 plugin in ImageJ ^21^. PSR-stained cross sections were imaged under bright-field light, and images were analyzed using ImageJ as described previously ^22^.

### 2.10 Statistical analyses

Results are presented as mean ± SD. Data were analyzed by unpaired t-tests with a two-sided α = 0.05. Significance was set at p < 0.05. Analyses were conducted with GraphPad Prism software version 10.5.0 (GraphPad Software, Boston, MA, USA).

## 3. Results

### 3.1 LPS elicits an inflammatory transcriptional response in skeletal muscle from young and old mice

To examine the skeletal muscle response to acute inflammatory stress in young and old mice, we administered LPS (4 mg/kg, i.p.) or PBS to young (4 months) and old (24 months) male C57BL/6J mice and collected quadriceps at 6 hours, 24 hours and 7 days (Figure 1A). We first performed RNA sequencing on quadriceps collected at 6 hours. Principal component analysis (PCA) separated the transcriptional profiles of LPS- and PBS-treated mice within both age groups, and differential expression analysis identified broad changes in gene expression in response to LPS (young: 1,817 upregulated and 1,576 downregulated genes; old: 2,553 upregulated and 2,734 downregulated genes) (Figure S1A,B,D,E). Pathway analysis revealed enrichment of tumor necrosis factor (TNF), nuclear factor kappa-light-chain-enchancer of activated B cells (NFκB) and Toll-like receptor (TLR) signaling in skeletal muscle from both young and old mice (Figure S1C,F). These inflammatory changes were accompanied by negative enrichment of extracellular matrix–related pathways in young mice and oxidative phosphorylation and ribosomal pathways in old mice.

**Figure 1.**
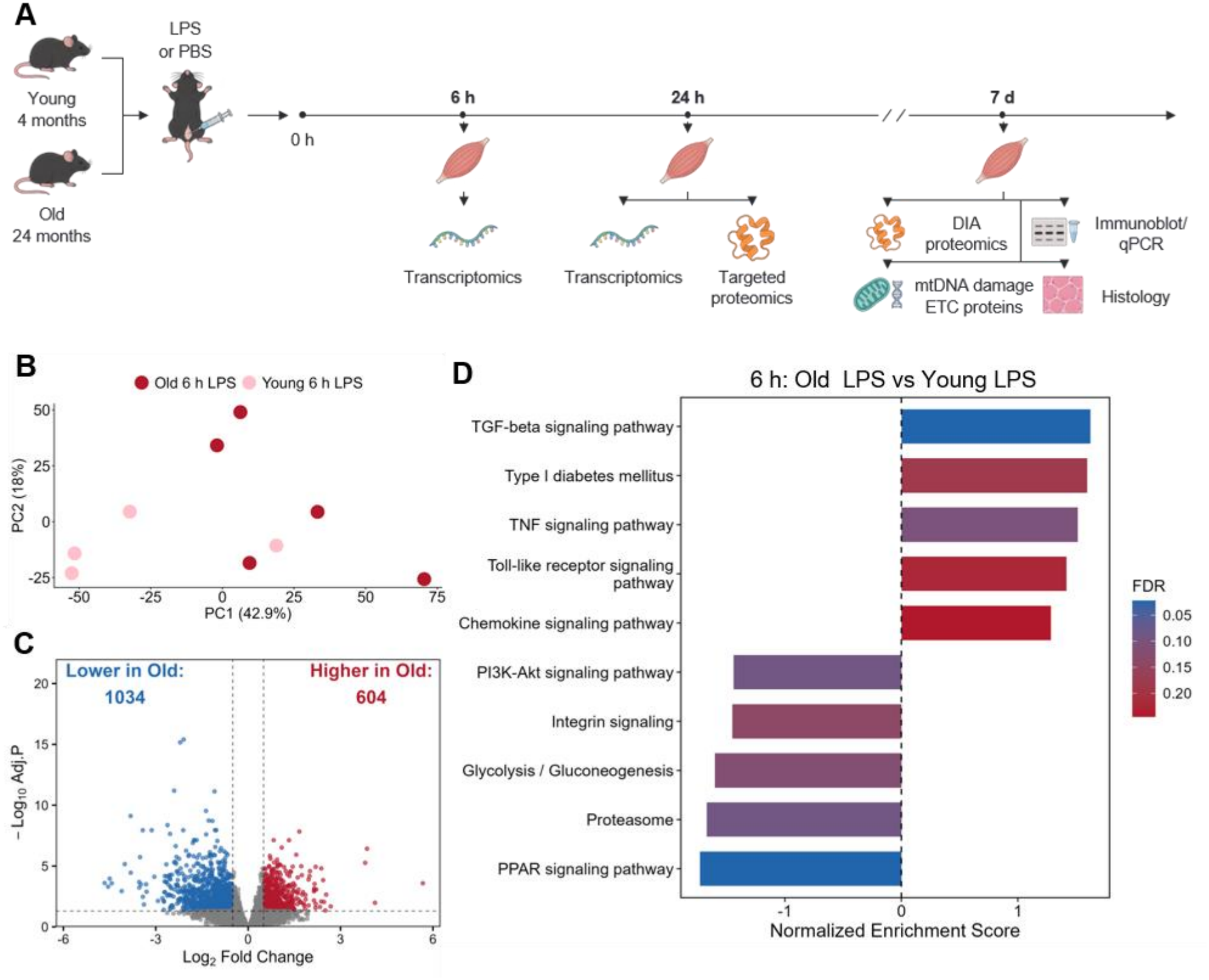
Experimental design and age-related differences in skeletal muscle transcriptional profiles 6 hours after LPS administration. (A) Young (4 months) and old (24 months) male C57BL/6 mice received intraperitoneal lipopolysaccharide (LPS; 4 mg/kg) or phosphate-buffered saline (PBS). Quadriceps were collected at 6 hours, 24 hours, and 7 days. RNA sequencing was performed at 6 and 24 hours, targeted proteomics at 24 hours, and data-independent acquisition (DIA) proteomics and targeted analyses of cellular senescence, mitochondrial damage, and muscle histology at 7 days. (B) PCA of quadriceps transcriptional profiles from LPS-treated young and old mice. (C) Volcano plot comparing LPS-treated old mice with LPS-treated young mice. (D) KEGG pathway enrichment analysis using GSEA. n = 4 LPS-treated young mice and n = 5 LPS-treated old mice for panels B–D.

To examine age-related differences during the early skeletal muscle response to LPS, we also compared the transcriptional profiles of skeletal muscle from LPS-treated old and young mice 6 hours post-injection. PCA showed partial overlap between age groups, with greater variability among old mice (Figure 1B). Differential expression analysis identified 604 genes with higher expression and 1,034 with lower expression in skeletal muscle from LPS-treated old mice compared with that from LPS-treated young mice (Figure 1C). Pathway analysis suggested a more inflammatory transcriptional profile in skeletal muscle from old mice compared with that from young mice, together with negative enrichment of metabolic and cellular maintenance pathways (Figure 1D).

### 3.2 Cellular senescence pathways are enriched in skeletal muscle from old mice 24 hours after LPS administration

We next examined the skeletal muscle transcriptome 24 hours after LPS or PBS administration. PCA separated the treatment groups in both young and old mice, with substantial changes in gene expression following LPS (Figure 2A,B,D,E). Pathway analysis revealed enrichment of TNF, NFκB, TLR and p53 signaling in both age groups (Figure 2C,F). These changes were accompanied by negative enrichment of pathways involving the muscle cytoskeleton, integrin signaling and extracellular matrix–receptor interactions. Thus, inflammatory transcriptional responses remained evident at 24 hours and coincided with changes in pathways involved in muscle structure and cell–matrix interactions.

**Figure 2.**
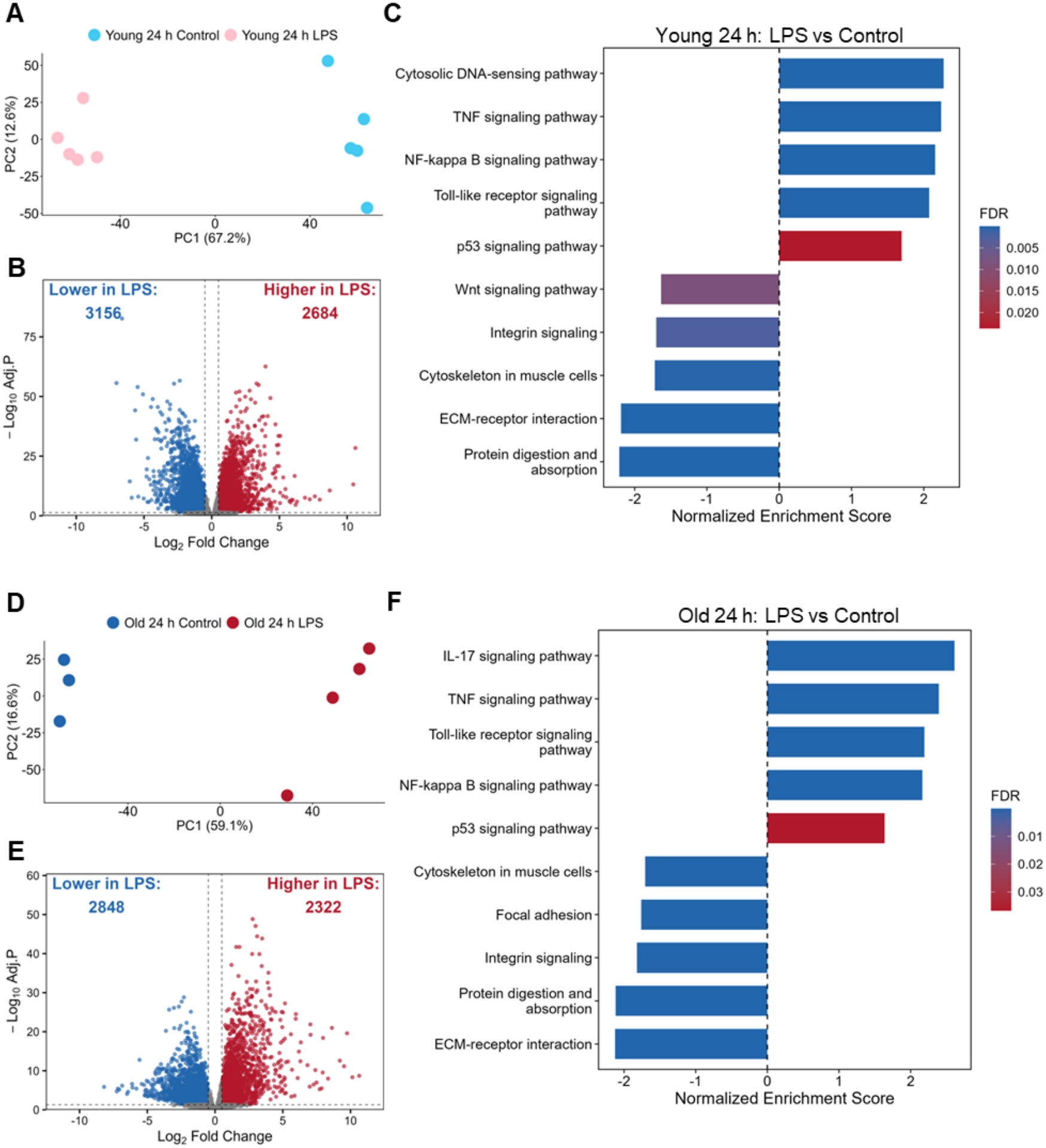
LPS induces inflammatory and cell–matrix transcriptional changes in skeletal muscle from young and old mice at 24 hours. (A) PCA of quadriceps transcriptional profiles from young mice. (B) Volcano plot comparing LPS-treated young mice with young controls. (C) KEGG pathway enrichment analysis using GSEA in young mice. (D) PCA of quadriceps transcriptional profiles from old mice. (E) Volcano plot comparing LPS-treated old mice with old controls. (F) KEGG pathway enrichment analysis using GSEA in old mice. n = 5 PBS-treated young mice and n = 5 LPS-treated young mice for panels A–C; n = 3 PBS-treated old mice and n = 4 LPS-treated old mice for panels D–G.

To examine age-group differences at the 24-hour time point, we compared skeletal muscle from LPS-treated old and young mice. Clearer separation by PCA and a larger number of differentially expressed genes at 24 hours than at 6 hours indicated greater transcriptional divergence between the age groups at this later time point (Figures 1B,C and 3A,B). Compared with skeletal muscle from LPS-treated young mice, that from LPS-treated old mice exhibited greater enrichment of TNF, transforming growth factor beta (TGFβ), cytokine–receptor and cellular senescence pathways, together with negative enrichment of focal adhesion, integrin, extracellular matrix–receptor, peroxisome proliferator-activated receptor (PPAR) and phosphoinositide 3-kinase-Protein Kinase B (PI3K–Akt) signaling pathways (Figure 3C). Consistent with these findings, the SenMayo pathway, a gene set curated for the identification of senescent cells ^23^, was enriched in skeletal muscle from old mice compared with that from young mice (Figure 3D). The transcriptional response following LPS in old mice compared to young mice likely reflects the influence of age and inflammatory stress, as only 198 genes differed between PBS-treated old and young mice (Figure S2). These findings identify a transcriptional program consistent with cellular senescence in skeletal muscle from old mice 24 hours after LPS administration.

**Figure 3.**
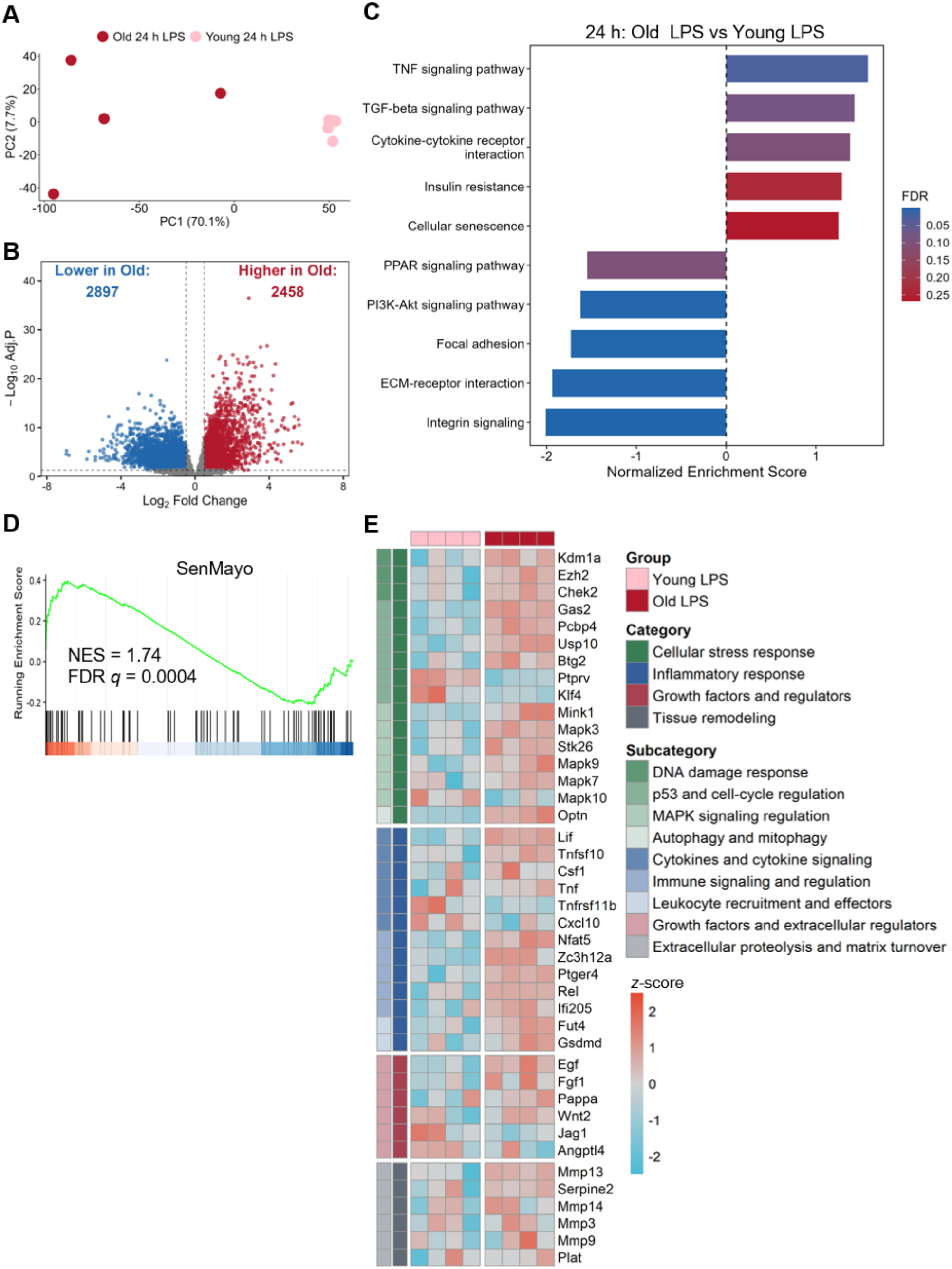
Transcriptional and targeted proteomic analyses reveal a cellular senescence program in skeletal muscle from old mice 24 hours after LPS administration. (A) PCA of quadriceps transcriptional profiles from LPS-treated young and old mice. (B) Volcano plot comparing LPS-treated old mice with LPS-treated young mice. (C) KEGG pathway enrichment analysis using GSEA. (D) GSEA of the SenMayo senescence gene set. (E) Targeted proteomic heatmap of proteins grouped into senescence categories. N = 5 LPS-treated young mice and n = 4 LPS-treated old mice for panels A–E.

### 3.3 Targeted proteomics reveals a senescent phenotype in skeletal muscle from old mice 24 hours after LPS administration

To examine phenotypes of cellular senescence, we performed targeted proteomics in quadriceps collected 24 hours after LPS administration. Compared with skeletal muscle from LPS-treated young mice, that from LPS-treated old mice showed differences in protein abundance across several core features of cellular senescence, including cellular stress responses, cell-cycle regulation, inflammation, and tissue remodeling (Figure 3E). Together, the transcriptional and targeted proteomic findings support the induction of a cellular senescence program in skeletal muscle from old mice following acute inflammatory stress.

### 3.4 Untargeted proteomics reveals sustained senescence programming and enrichment of muscle repair pathways in skeletal muscle from old mice 7 days after LPS administration

To examine the broader and sustained skeletal muscle response to LPS, we next performed unbiased data-independent acquisition (DIA) proteomics 7 days after administration. PCA separated samples from LPS-treated old and young mice (Figure 4A). Compared with skeletal muscle from young mice, that from old mice had higher abundance of 198 proteins and lower abundance of 69 proteins (Figure 4B). Pathway analysis identified enrichment of the reactive oxygen species pathway, peroxisomal and unfolded protein response pathways, together with negative enrichment of glycolysis. Myogenesis and mammalian target of rapamycin complex 1 (mTORC1) signaling pathways showed bidirectional regulation, with distinct subsets of proteins being either upregulated or downregulated (Figure 4C). To examine the basis for enrichment in both directions, we assessed the abundance patterns of proteins assigned to each pathway (Figure S3). Within the mTORC1 signature, these differences included higher abundance of selected proteins involved in endoplasmic reticulum protein folding and redox regulation, alongside lower abundance of proteins involved in collagen processing and carbohydrate metabolism (Figure S3A). Compared with skeletal muscle from LPS-treated young mice, that from LPS-treated old mice showed higher abundance of selected myogenesis-associated proteins involved in structural maintenance and cellular stress responses, together with lower abundance of proteins involved in energy metabolism and basement-membrane organization (Figure S3B).

**Figure 4.**
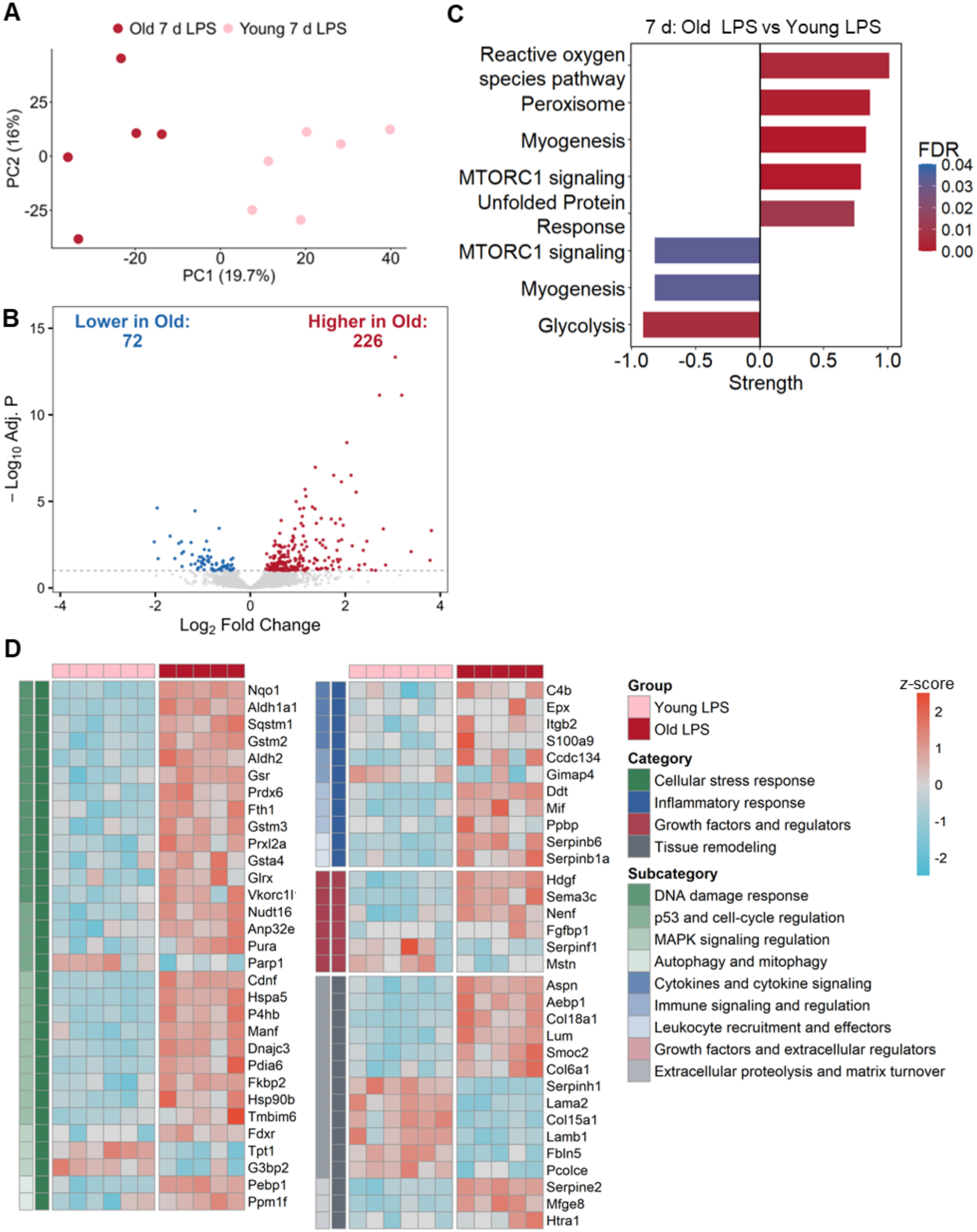
DIA proteomics reveals a sustained senescent phenotype and muscle stress response in skeletal muscle from old mice 7 days after LPS administration. (A) PCA of quadriceps proteomic profiles from LPS-treated young and old mice. (B) Volcano plot comparing LPS-treated old mice with LPS-treated young mice. (C) STRING Pathway enrichment analysis. (D) Heatmap of relative protein abundance across senescence categories. n = 6 LPS-treated young mice and n = 5 LPS-treated old mice for panels A–D.

We next examined the 7-day DIA proteomic data using the same senescence categories assessed by targeted proteomics at 24 hours. Consistent with the 24-hour findings, skeletal muscle from LPS-treated old mice differed from that of LPS-treated young mice in the abundance of proteins involved in cellular stress, DNA damage responses, p53 regulation, immune signaling, and extracellular matrix organization (Figure 4D). Together, these findings show that changes in muscle stress and repair pathways are accompanied by a persistent proteomic signature of cellular senescence in skeletal muscle from old mice.

### 3.5 Targeted analyses demonstrate a persistent senescent phenotype in skeletal muscle from old mice

To further examine cellular senescence following LPS administration, we measured hallmark features of senescence in skeletal muscle collected at 7 days. Compared with skeletal muscle from PBS-treated old mice, that from LPS-treated old mice exhibited higher levels of the DNA damage response marker γH2AX and the cyclin-dependent kinase inhibitor p21 (Figure 5A–D), together with lower abundance of the nuclear integrity marker Lamin B1 (Figure 5E,F). Gene-expression analysis further revealed higher expression of a diverse set of senescence factors, including *p21*, *Glb1*, and *Bcl2*, with a trending increase in *Mmp3* (*P* = 0.066). *p16^Ink4a^* expression did not differ significantly between groups, which is consistent with previous reports of a senescent phenotype in skeletal muscle ^12, 16^. In the corresponding analyses of skeletal muscle from young mice, LPS increased γH2AX abundance, whereas p21, Lamin B1, and the measured transcripts did not differ significantly between treatment groups (Figure S4). The increase in γH2AX suggests that skeletal muscle from young mice mounted a DNA damage response to inflammatory stress without exhibiting the accompanying senescent phenotype observed in old mice at 7 days. These findings demonstrate a persistent senescent phenotype in skeletal muscle from old mice 7 days after acute inflammatory stress that was not detected in young mice.

**Figure 5.**
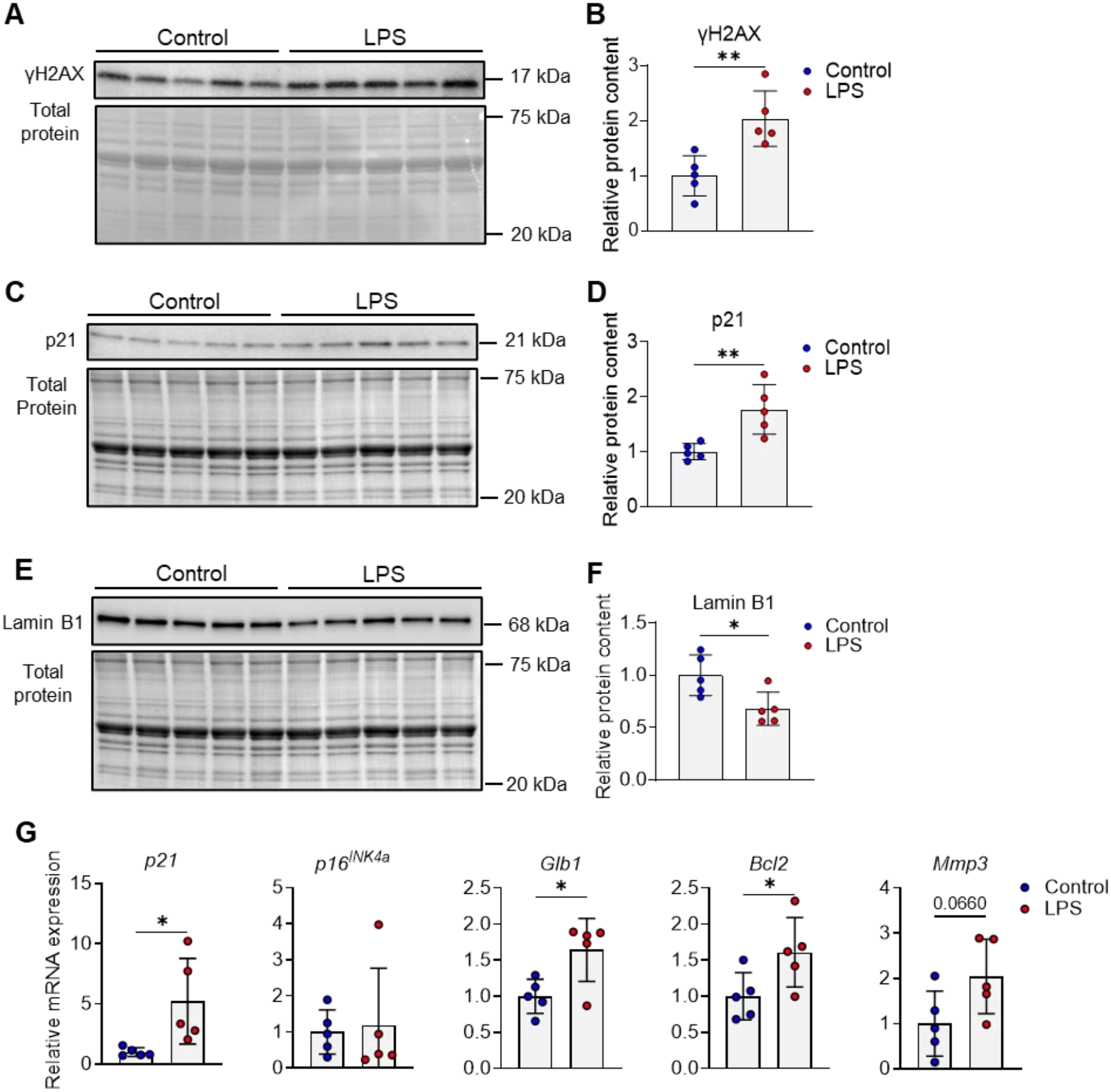
LPS induces a persistent senescent phenotype in skeletal muscle from old mice. Analyses were performed in quadriceps from PBS-treated and LPS-treated old mice. (A, B) Representative immunoblots and quantification of γH2AX. (C, D) Representative immunoblots and quantification of p21. (E, F) Representative immunoblots and quantification of Lamin B1. (G) qPCR analysis of *p21*, *p16^Ink4a^*, *Glb1*, *Bcl2*, and *Mmp3* expression. Data are mean ± SD. *P < 0.05; **P < 0.01, as assessed by unpaired two-tailed *t*-tests. n = 5 PBS-treated old mice and n = 5 LPS-treated old mice for panels A–G.

### 3.6 Features of skeletal muscle pathology are present in old mice 7 days after LPS

Mitochondrial damage is associated with skeletal muscle dysfunction and cellular senescence. We therefore examined mtDNA damage and electron transport chain protein abundance following LPS administration. At 7 days, skeletal muscle from LPS-treated old mice exhibited greater mtDNA damage than that from PBS-treated old mice (Figure 6A,B). The abundance of representative proteins from electron transport chain complexes III and IV was also lower, whereas those from complexes I, II, and V did not differ significantly between treatment groups (Figure 6C,D). The corresponding mitochondrial measurements did not differ significantly between LPS- and PBS-treated young mice (Figure S5A–D).

**Figure 6.**
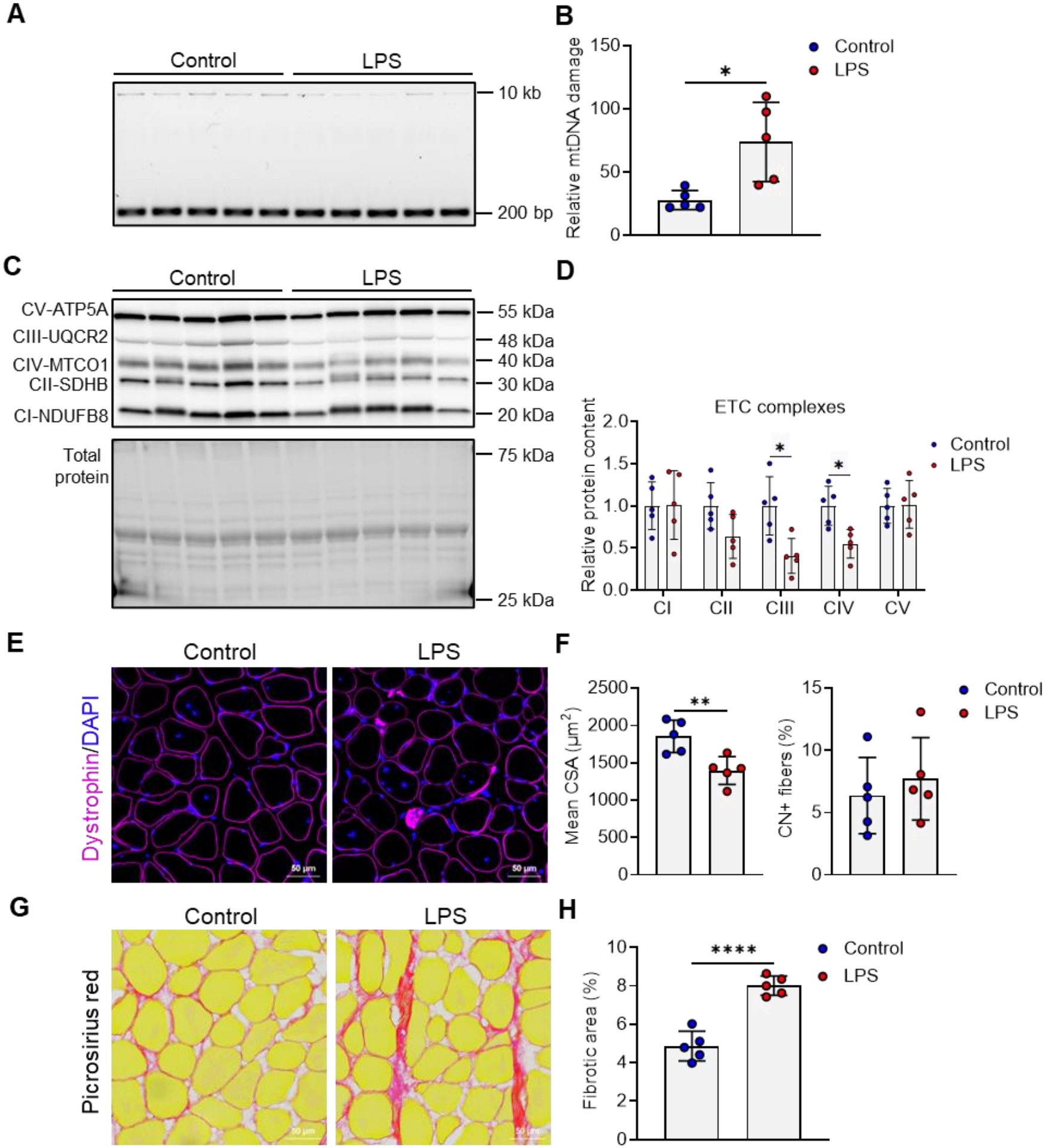
Mitochondrial damage, muscle fiber atrophy, and fibrosis are evident in skeletal muscle from old mice 7 days after LPS administration. Analyses were performed in quadriceps from PBS-treated and LPS-treated old mice. (A, B) Representative mtDNA amplification products and quantification of relative mtDNA damage. (C, D) Representative immunoblots and quantification of proteins from ETC complexes I–V. (E, F) Representative dystrophin and DAPI staining of quadriceps cross sections and quantification of mean muscle fiber cross-sectional area (CSA) and centrally nucleated (CN) fibers. Scale bar, 50 μm. (G, H) Representative PSR staining and quantification of fibrotic area. Scale bar, 50 μm. Data are mean ± SD. *P < 0.05; **P < 0.01; ****P < 0.0001, as assessed by unpaired two-tailed *t* tests. n = 5 PBS-treated old mice and 5 LPS-treated old mice for panels A-H.

Senescent cell accumulation in skeletal muscle is associated with fibrosis and muscle fiber atrophy ^12, 16^. Thus, we examined whether the senescent phenotype following LPS administration was accompanied by similar structural pathology. Histological analysis revealed lower mean muscle fiber cross-sectional area (CSA) in skeletal muscle from LPS-treated old mice compared with that from PBS-treated old mice, without a significant difference in the proportion of centrally nucleated fibers (Figure 6E,F). The absence of a significant increase in centrally nucleated fibers suggests that muscle fiber atrophy was not accompanied by a pronounced regenerative response following LPS. PSR demonstrated greater fibrotic area following LPS administration (Figure 6G,H). Muscle fiber CSA, central nucleation, and fibrotic area did not differ significantly between treatment groups in young mice (Figure S5E–H). Together, these findings link persistent cellular senescence with mitochondrial damage, myofiber atrophy, and fibrosis in skeletal muscle from old mice, consistent with the tissue pathology associated with senescent cell accumulation.

## 4. Discussion

In this study, we demonstrate that a single LPS challenge induces cellular senescence and prolonged skeletal muscle pathology in old, but not young, mice. A persistent senescent phenotype was accompanied by mtDNA damage, reduced ETC complexes III and IV, myofiber atrophy, and fibrosis in skeletal muscle from old mice. Young mice resolved the acute inflammatory stress without developing a cellular senescence response or skeletal muscle pathology. These findings implicate cellular senescence as an age-dependent mechanism in the sustained muscle response to infection-associated inflammatory stress with aging.

Previous work has established that LPS induces skeletal muscle inflammation, proteolysis, and atrophy, and that inhibition of TLR4 signaling attenuates these effects^24^. LPS also causes mitochondrial structural damage in skeletal muscle ^25^. LPS exposure has also been linked to p53-p21 signaling in skeletal muscle and cultured myoblasts ^26^. Less is understood about how the senescent phenotype develops in skeletal muscle following LPS-induced inflammatory stress and whether its persistence differs with age. By examining young (4 months) and old (24 months) mice at 6 hours, 24 hours, and 7 days, we assessed cellular senescence in an age-dependent manner within the progression from acute inflammatory signaling to prolonged muscle pathology. Both age groups mounted an inflammatory transcriptional response at 6 hours, whereas their transcriptional profiles became more divergent at 24 hours, when transcriptomic and targeted proteomic findings supported the induction of a cellular senescence program in skeletal muscle from old mice. At the protracted 7-day time point, DIA proteomics and targeted analyses provided further evidence of cellular senescence in old mice, accompanied by mitochondrial damage, myofiber atrophy, and fibrosis. The corresponding measurements in young mice showed increased γH2AX, with no significant differences in the other senescence markers, mitochondrial measurements, or histological outcomes. These comparisons extend the established effects of LPS on muscle by identifying sustained cellular senescence as a feature of the prolonged pathological response in old mice.

The persistence of cellular senescence alongside muscle stress and repair responses raises the possibility that senescent cells contribute to the prolonged tissue pathology following inflammatory stress. Previously, our group demonstrated that p21 overexpression is sufficient to induce cellular senescence, mitochondrial dysfunction, atrophy, and fibrosis in skeletal muscle ^12^. Here, p21 expression and protein abundance were elevated 7 days after LPS administration in old mice, together with increased DNA damage signaling and loss of Lamin B1. The findings identify p21 as a candidate mediator of the senescent phenotype following inflammatory stress. Cell-type-specific approaches will be important to determine which cells become senescent and how they contribute to the muscle phenotype. Resolving the contributions of myofibers and resident or infiltrating mononuclear cells will help establish the cellular sources and consequences of sustained senescence programming.

A strength of this investigation is the use of a defined infection-associated inflammatory challenge to examine molecular responses and subsequent muscle pathology across several time points in young and old mice. At the same time, the 7-day endpoint leaves the longer-term course of the senescent phenotype and muscle pathology unresolved. Extended follow-up is needed to determine whether both resolve after a delay or persist as an enduring pathological state. Genetic and pharmacological strategies to clear senescent cells will also be important to determine whether these cells contribute causally to the pathology and whether their removal improves recovery. The sustained elevation of BCL-2 in aged muscle following LPS, together with higher abundance of TMBIM6 and HSPA5, proteins linked to BCL-2-regulated survival at 7 days, raises the possibility that anti-apoptotic mechanisms contribute to senescent-cell persistence. These observations provide a rationale for testing whether BCL-2 family inhibitors such as navitoclax (ABT263), or BCL-xL-selective proteolysis-targeting chimeras (PROTACs), promote senescent-cell clearance and improve muscle recovery following infection-associated inflammatory stress with aging ^27, 28^. Assessing muscle function alongside molecular and structural outcomes will further establish the consequences of persistent senescence and the therapeutic relevance of senescent cell clearance. Our study was also limited to male mice. Whether female mice exhibit a similar senescent phenotype and prolonged skeletal muscle pathology following acute infection-associated inflammatory stress remains to be determined.

Taken together, our findings identify cellular senescence as a sustained response to acute infection-associated inflammatory stress in skeletal muscle from old mice and a tractable candidate mechanism contributing to prolonged muscle pathology with aging.

## ACKNOWLEDGEMENTS

This work was supported by the National Institutes of Health under grants R00 AG081898 (D.A.E.) and R35 GM151038 (R.T.M.). P.J.K. was supported by T32HD071866. M.J.Y. was supported by the Irene Diamond Fund/American Federation for Aging Research Supplemental Award. This research was conducted while D.A.E was an AFAR Grant for Junior Faculty awardee. Research reported in this publication was supported by the Oklahoma Nathan Shock Center (P30AG050911).

## AUTHOR CONTRIBUTIONS

K.P. and D.A.E. conceived the study. K.P., D.A.E. and M.J.Y. designed the study. A.Y., R.P.R., J.R.R., C.M.D., A.E.T.M., R.T.M., and M.J.Y. contributed to the methodology. K.P. and M.J.Y. performed the experiments. B.F.M. and T.J.L. performed the proteomic analysis. K.P. and P.J.K. analyzed the data and prepared the figures. K.P. and D.A.E. drafted the manuscript. D.A.E. supervised the study. All authors reviewed and approved the manuscript.

## DATA AVAILABILITY STATEMENT

The data that support the findings of this study are available in the supplementary material of this article. All other data are available from the corresponding author upon reasonable request.

---

**Figure S1.**
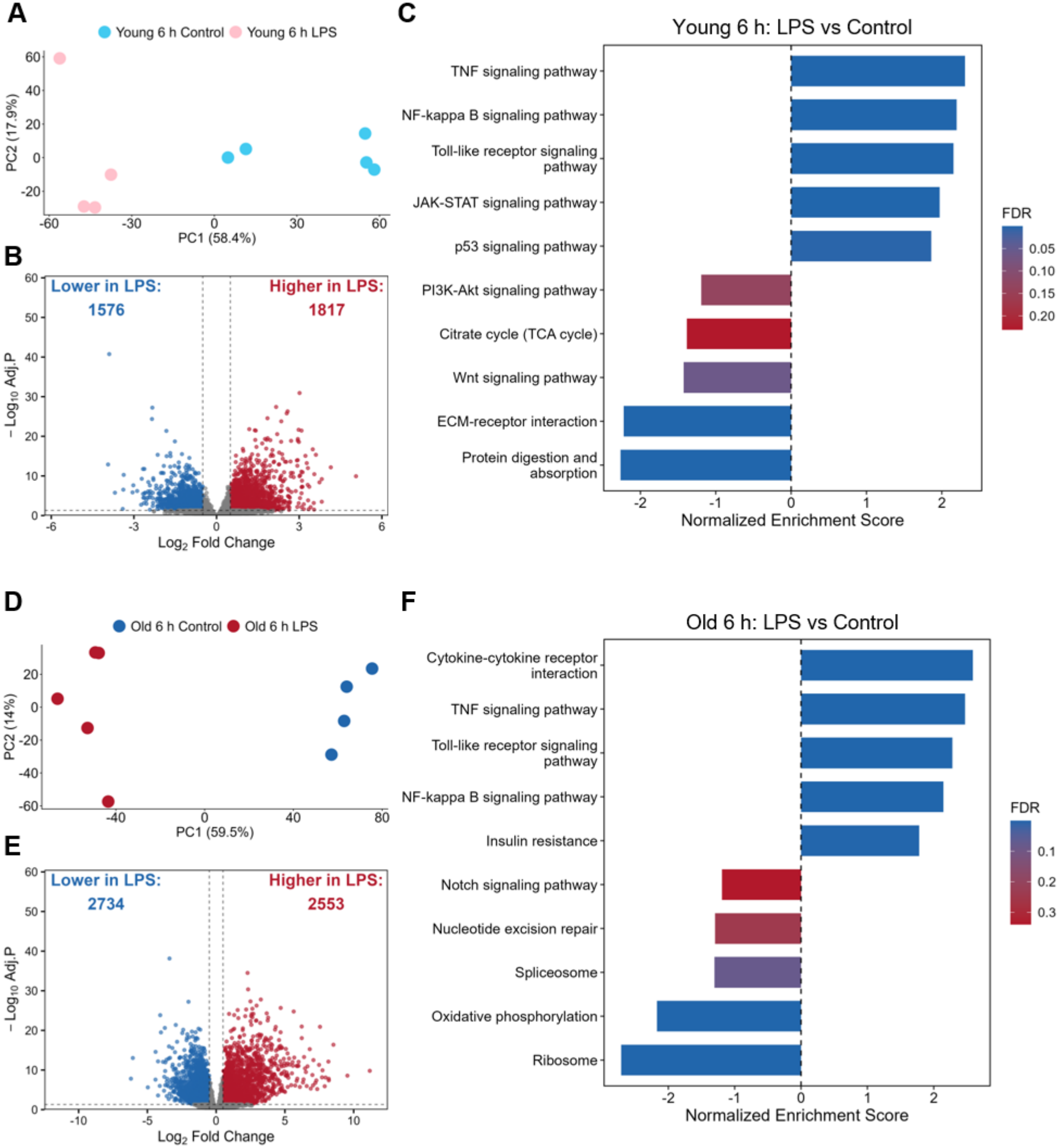
LPS induces inflammatory and metabolic transcriptional changes in skeletal muscle from young and old mice at 6 hours. (A) PCA of quadriceps transcriptional profiles from young mice. (B) Volcano plot comparing LPS-treated young mice with young controls. (C) KEGG pathway enrichment analysis using GSEA in young mice. (D) PCA of quadriceps transcriptional profiles from old mice. (E) Volcano plot comparing LPS-treated old mice with old controls. (F) KEGG pathway enrichment analysis using GSEA in old mice. n = 5 PBS-treated young mice, n = 4 LPS-treated young mice, for panels A–C; n = 4 PBS-treated old mice, and n = 5 LPS-treated old mice for panels D–F.

**Figure S2.**
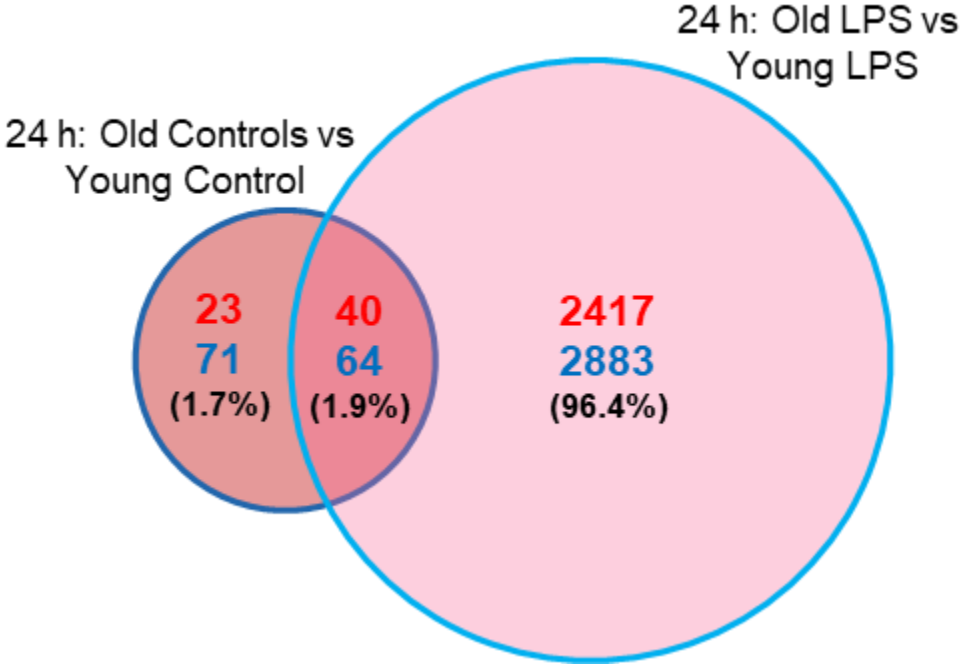
Comparison of age-group differences in skeletal muscle gene expression under PBS- and LPS-treated conditions. Venn diagram showing the overlap between differentially expressed genes identified by comparing old and young mice under PBS- and LPS-treated conditions. n = 5 PBS-treated young mice, n = 5 LPS-treated young mice, n = 3 PBS-treated old mice, and n = 4 LPS-treated old mice.

**Figure S3.**
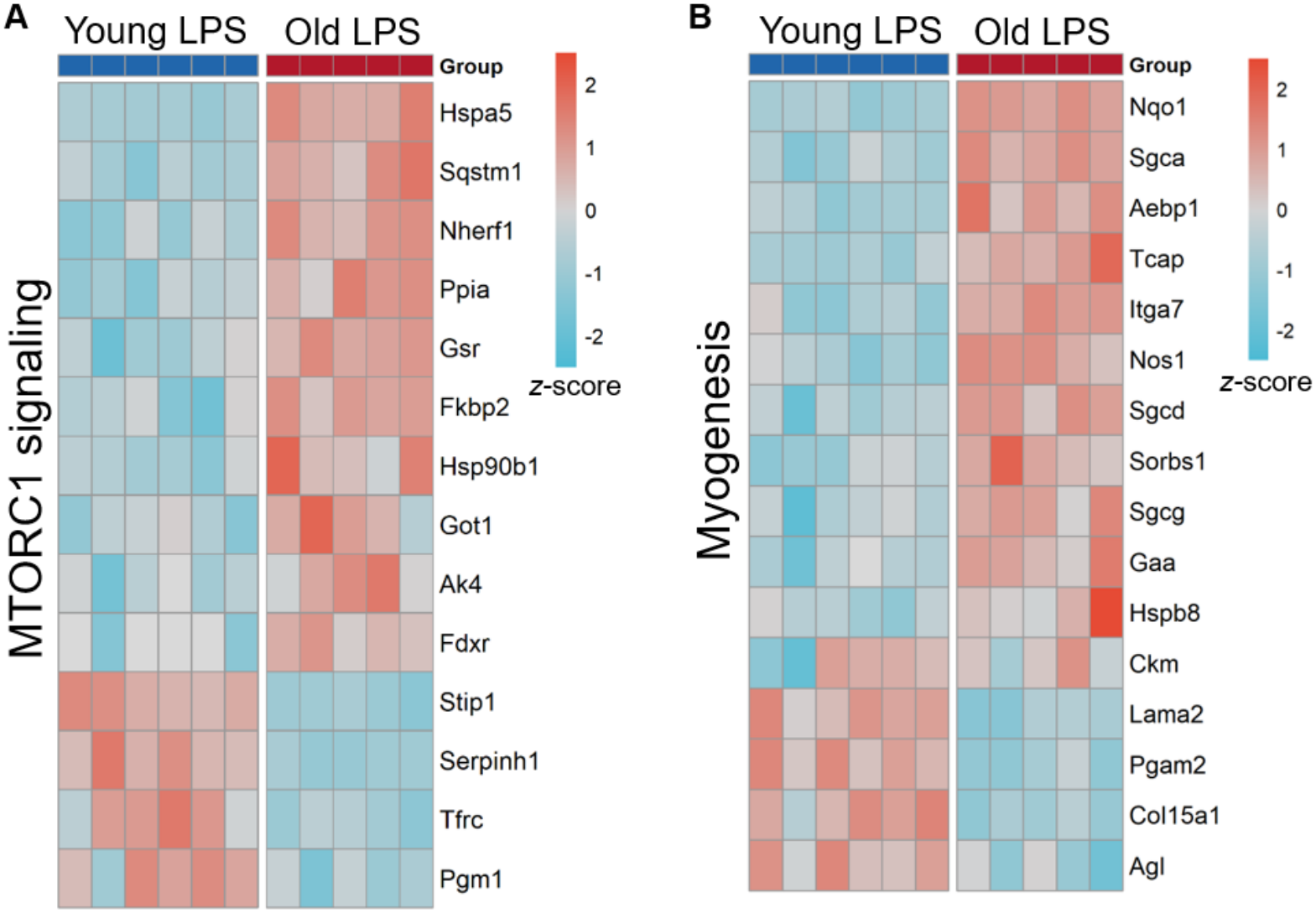
Age-group differences in mTORC1 and myogenesis protein signatures 7 days after LPS administration. Heatmaps showing the relative abundance of proteins assigned to (A) mTORC1 signaling and (B) myogenesis. n = 6 LPS-treated young mice and n = 5 LPS-treated old mice.

**Figure S4.**
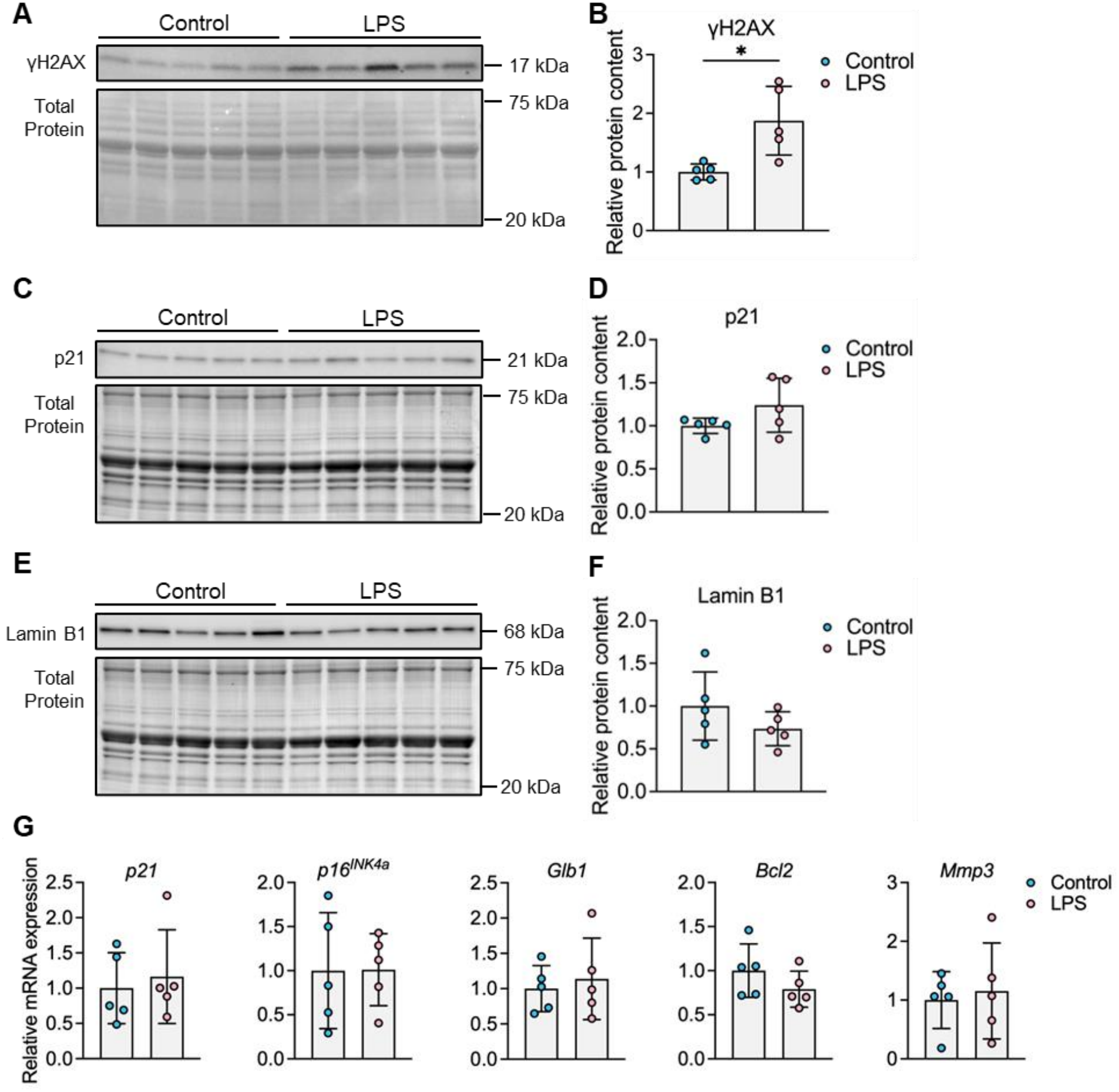
Senescence markers in skeletal muscle from young mice 7 days after LPS administration. Analyses were performed in quadriceps from PBS-treated and LPS-treated young mice. (A, B) Representative immunoblots and quantification of γH2AX. (C, D) Representative immunoblots and quantification of p21. (E, F) Representative immunoblots and quantification of Lamin B1. (G) qPCR analysis of *p21*, *p16^Ink4a^*, *Glb1*, *Bcl2*, and *Mmp3* expression. Data are mean ± SD. *P < 0.05, as assessed by unpaired two-tailed *t*-tests. n = 5 PBS-treated young mice and n = 5 LPS-treated young mice for panels A–G.

**Figure S5.**
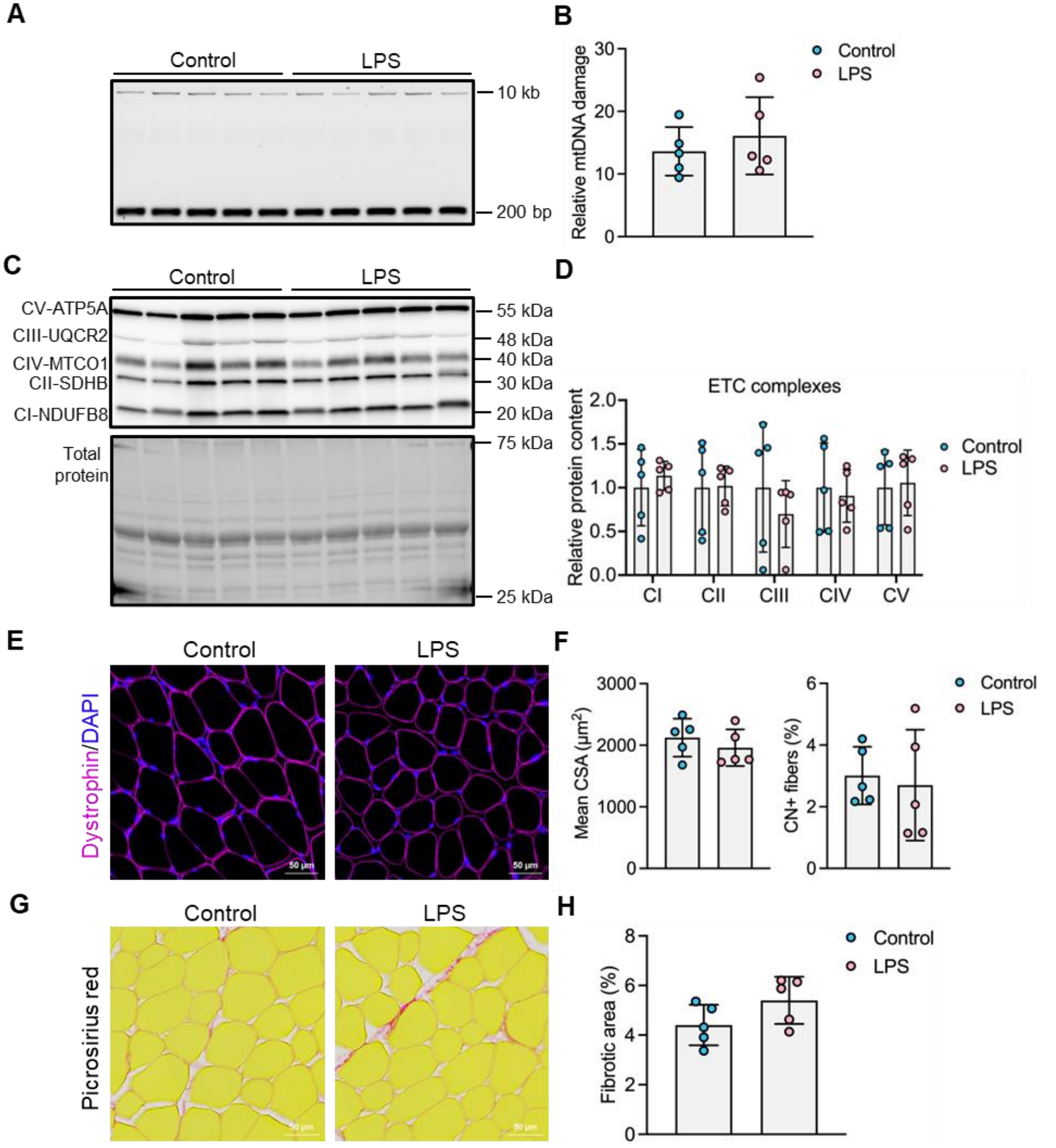
Mitochondrial and histological measurements in skeletal muscle from young mice 7 days after LPS administration. Analyses were performed in quadriceps from PBS-treated and LPS-treated young mice. (A, B) Representative mtDNA amplification products and quantification of relative mtDNA damage. (C, D) Representative immunoblots and quantification of proteins from ETC complexes I–V. (E, F) Representative dystrophin and DAPI staining of quadriceps cross sections and quantification of mean muscle fiber cross-sectional area (CSA) and centrally nucleated (CN) fibers. Scale bar, 50 μm. (G, H) Representative PSR staining and quantification of fibrotic area. Scale bar, 50 μm. Data are mean ± SD, as assessed by unpaired two-tailed *t* tests. n = 5 PBS-treated young mice and n = 5 LPS-treated young mice for panels A–H.

