## Supplemental Table 1 for "Bacterial infection-associated inflammatory stress induces cellular senescence and skeletal muscle pathology in aged mice"

| **Supplementary Table 1**. qPCR assay IDs for selective senescence factors. | |
| --- | --- |
| Target | Assay ID |
| *p21* | Mm.PT.58.5884610 |
| *p16^INK4a^* | Mm.PT.58.42804808 |
| *Glb1* | Mm.PT.58.8893651 |
| *Bcl2* | Mm.PT.58.7362966 |
| *Mmp3* | Mm.PT.58.9719290 |
| *Tbp* | Mm.PT.39a.22214839 |
| qPCR, quantitative polymerase chain reaction; p21, Cyclin-dependent kinase inhibitor 1A; p16^INK4a^, Cyclin-dependent kinase inhibitor 2A; Glb1, Galactosidase beta 1; Bcl2, B-cell lymphoma 2; Mmp3, Matrix metallopeptidase 3; Tbp, TATA-box binding protein. | |
