## Supplemental Table 2 for "Bacterial infection-associated inflammatory stress induces cellular senescence and skeletal muscle pathology in aged mice"

| **Supplementary Table 2**. Primer sequences for amplification of long and short mtDNA fragments by PCR and qPCR. | |
| --- | --- |
| **Primer** | **Sequence** |
| Forward primer (short and long fragments) | 5’-GCCAGCCTGACCCATAGCCAT AAT-3’ |
| Reverse long fragment (222 bp) | 5’-GAGAGATTTTATGGGTGTAATGCGG-3’ |
| Reverse short fragment (10 kb) | 5’-GCCGGCTGCGTATTCTACGTTA-3’ |
| PCR, polymerase chain reaction; qPCR, quantitative polymerase chain reaction; mtDNA, mitochondrial DNA. | |
